# A multi-omics dataset tracking the response of grassland soil microbial communities to dry-down

**DOI:** 10.64898/2026.12.10.772063

**Authors:** Peter F. Chuckran, Nikita Gounder, Katerina Estera-Molina, Marcel Huntemann, Robert Riley, Neha Varghese, Cody Webb, Simon Roux, T.B.K. Reddy, Chris Daum, Kurt LaButti, Nikos C. Kyrpides, Tijana Glavina del Rio, Emiley A. Eloe-Fadrosh, Kent J. Bloodsworth, Rosalie K. Chu, Elizabeth Eder, James M. Fulcher, Chelsea Hutchinson Bunch, Priscila M. Lalli, Vanessa Paurus, Kylee Tate, George Michael Allen, Noah Sokol, Gareth Trubl, Mary K. Firestone, Jennifer Pett-Ridge, Steven J. Blazewicz

## Abstract

Soil water content is a strong determinant of belowground microbial function; however, the influence of soil drying rate on microbial community activity is rarely observed. Here, we present multi-omics data from a laboratory incubation in which Mediterranean grassland soil microcosms containing rhizosphere inputs from plants grown under natural-abundance CO_2_ or ^13^CO_2_ were dried at two different rates, over the course of either 6 or 12 weeks, and then maintained at a low soil moisture for 3 months. This dataset includes metagenomes, metatranscriptomes, viromes, metabolomes, lipidomes, and metaproteomes throughout the timeseries. These integrated data products provide an extensive view of the molecular controls underpinning soil microbial community response to drying and can serve as a valuable resource to researchers seeking to better understand this critical transitional period in soils.

## BACKGROUND AND SUMMARY

Soil drying strongly affects microbial growth, survival, community composition, and biogeochemical processes ^1–3^. Although the severity and duration of drying are known to alter microbial activity ^4,5^, the molecular controls of this process have not been extensively studied. Here, we present a multi-omics dataset from a controlled laboratory incubation where grassland soil microcosms were subjected to two different drying rates. These data include liquid chromatography-mass spectrometry (LC-MS), Fourier transform ion cyclotron resonance (FTICR), nuclear magnetic resonance (NMR), and DNA and RNA sequencing.

The sequencing data in this study includes community-level DNA (metagenomes), messenger RNA (metatranscriptomes), and viral size fraction DNA (viromes). Metagenomes and viromes capture both community composition and functional potential, and have been previously used to determine the response of microbial ^6^ and viral ^7,8^ community composition to soil moisture. Metatranscriptomes provide a snapshot of community gene expression at a given timepoint ^9^—highlighting the gene pathways and metabolic processes that might be active at a moment in time. Previously, this approach has been used to track transcriptional activity of soil microbes and viruses to changes in soil moisture ^10–13^; however, how transcriptional responses are influenced by desiccation rate is not well understood.

We have paired these data with bioanalytical techniques measuring lipids, metabolites, and proteins in the soil. Microbes altering their physiology in response to desiccation influence these pools ^8,14^, highlighting functional strategies for survival. LC-MS can be used to track changes in the abundance of specific proteins, lipids, and metabolites ^15^, and FTICR and NMR have previously been used to measure metabolites and ^13^C-labelled substrate in dry soil ^16^. Pairing these analytical data with sequencing can provide a more accurate and holistic view of soil microbial community responses to change. Although DNA and RNA can provide insight into community composition, genetic potential, and transcriptional activity, changes in genetic potential or transcript levels do not necessarily correspond with meaningful changes in realized microbial activity or process rates ^17,18^. Integrating sequencing-based and molecular measurements therefore enables cross-level comparisons among community composition, genetic potential, transcriptional patterns, and measured molecular products during dry-down. This resource can support analyses of microbial and viral responses to contrasting soil-drying trajectories and the molecular changes associated with soil drying.

## METHODS

### 1. Field and Incubation Methods

Soils were collected from Hopland Research and Extension Center (HREC) in Hopland CA (39° 00′ 14.6′′ N, 123° 05′ 09.1′′ W), a Mediterranean grassland ecosystem characterized by cool wet winters and warm dry summers. The soils are of the Squawrock-Witherell complex, and the field site is largely dominated by naturalized annual grasses such as wild oat grass, *Avena barbata.* Soil was collected in fall of 2022, from pits dug from 0-20 cm. The soil was immediately taken to the Oxford Tract Greenhouse at University of California Berkeley, and homogenized by passing through a 2 mm sieve, with rocks and roots removed. Soil was then packed into 180 PVC columns (2.5 cm diameter and 20 cm length), with 172 g (dry-weight) each, replicating the field site bulk density. Germinated *A. barbata* seeds were placed in each column. After two weeks, these plant microcosms moved to growth chambers containing either 99 atom% ^13^C-labeled CO_2_ or natural abundance ^12^CO_2_ ^19,20^, and grown to maturity for 16 weeks (Fig. 1A). Plants were grown under ambient light from February to June; under a photoperiod that ranged from 12.5 h to 14.4 of light per day. At the end of the growth period, aboveground biomass was clipped and removed, and the microcosm were cut, with the upper 10 cm of the soil column kept intact. Microcosms, which were at an average gravimetric water content (GWC) of 20.7% were then adjusted to 25% GWC, capped, and allowed to equilibrate for 48 h. These PVC microcosms were then capped and attached to LICOR LI-610 dew point generators with secondary flow-controllers, allowing for controlled airflow through the microcosms (Fig. 1B).

**Figure 1:**
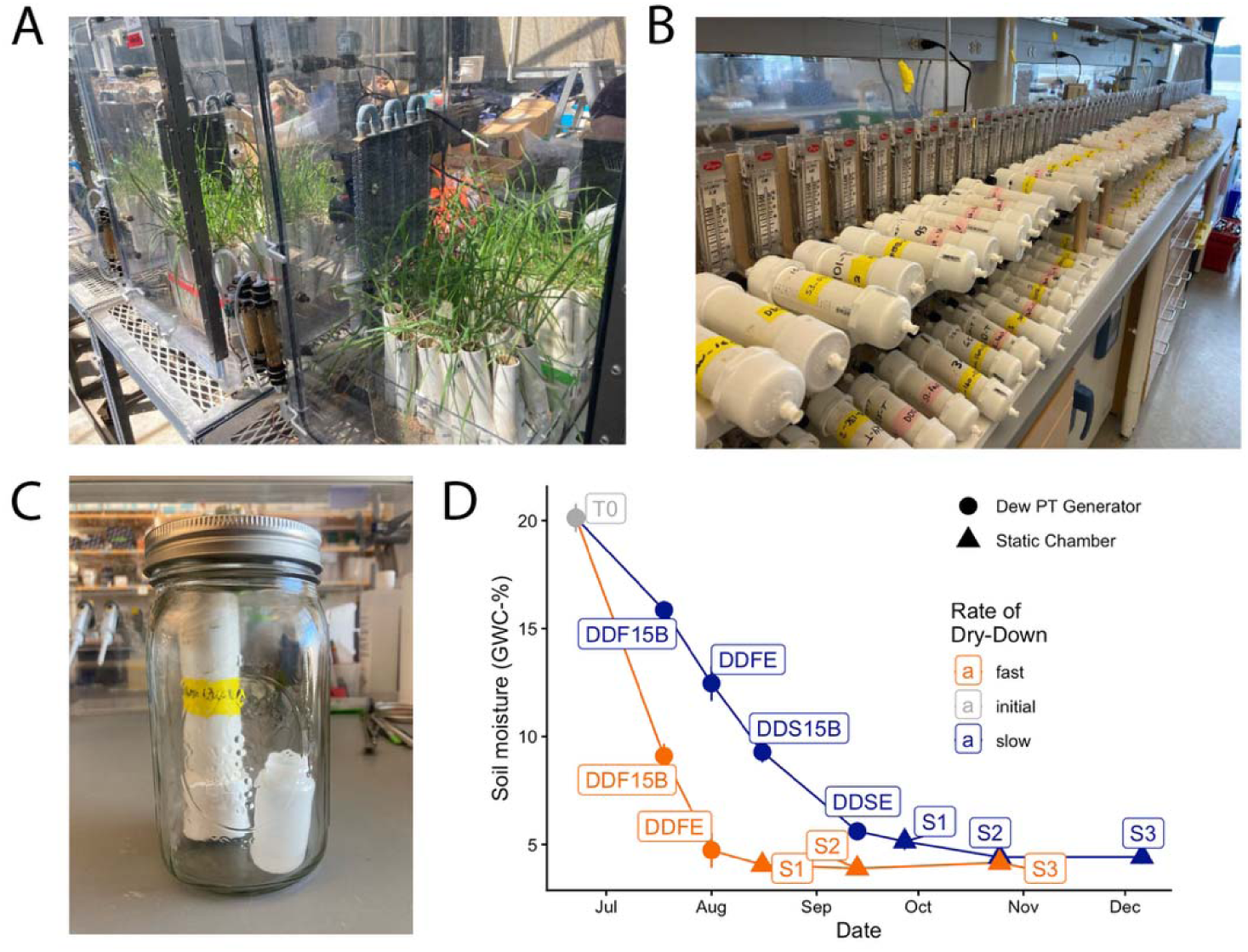
Overview of project design where soils with an intact rhizosphere were dried at controlled rates. A) ^13^CO_2_ plant growth chambers containing *Avena barbata* plants in PVC microcosms filled with annual grassland soil from Hopland, CA. B) Soil microcosms attached to a dew point generator via flow controllers, allowing for precise control of humidity and airflow through microcosms. C) Static chamber holding microcosms at target soil moisture of 4% gravimetric water content (GWC). D) Soil GWC over the course of the experiment, with each point representing a destructive sampling (n = 4). Color indicates dry-down rate of either 6 weeks (orange; fast) or 12 weeks (blue; slow) and point shape indicates the sample environment (attached to a dew point generator or in a static chamber). Labels display collection name for samples listed in Table 1.

**Figure 2:**
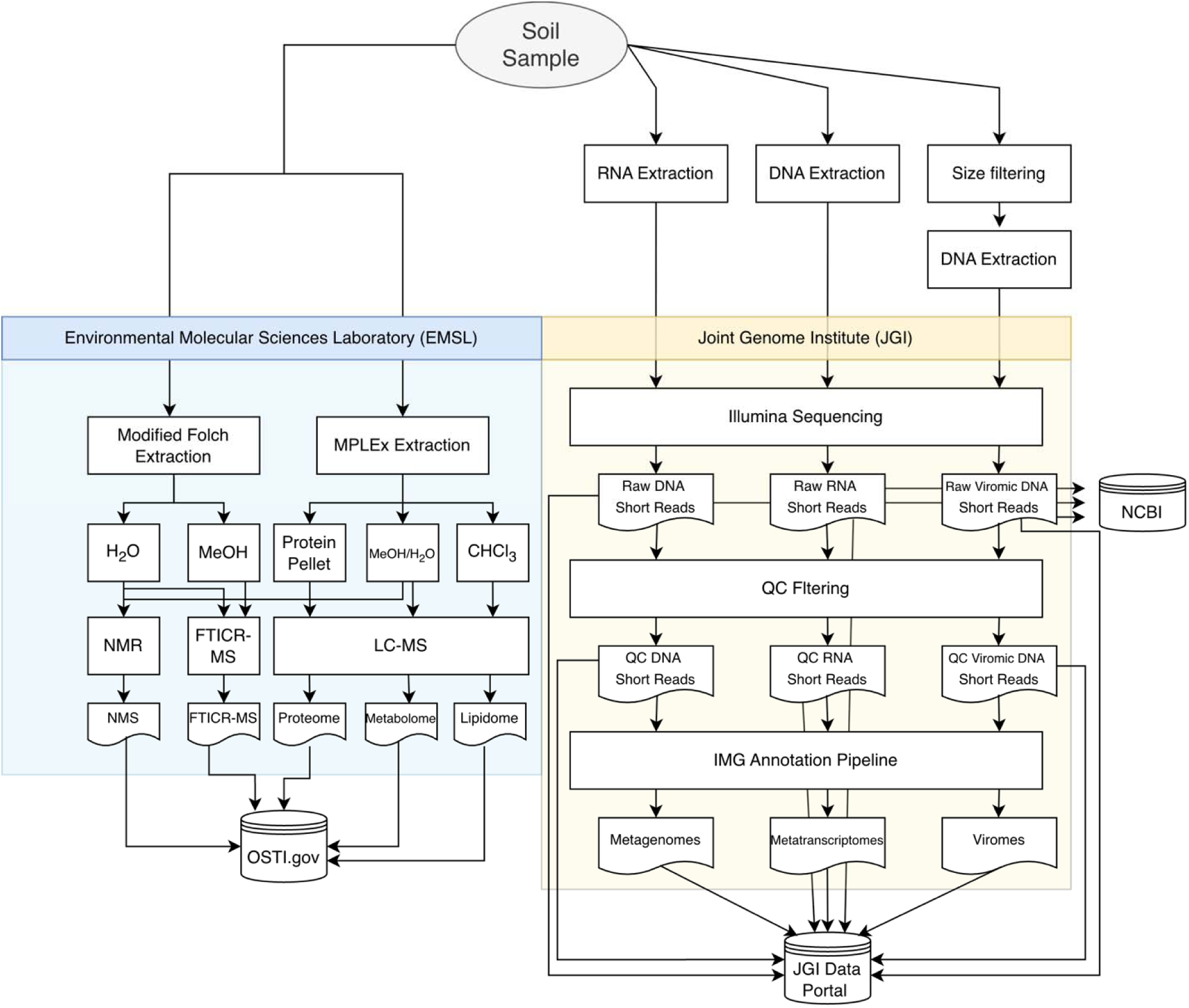
An overview of the sample processing workflow used for samples exposed to a controlled soil drying study. Molecular analyses of soil organic matter, lipids, and proteins were carried out by the Environmental Molecular Science Laboratory (EMSL; highlighted in blue) and DNA, RNA, and size filtered extracts were sequenced and analyzed by the Joint Genome Institute (JGI; highlighted in yellow).

**Table 1.** Accession number and sample metadata for metagenomes, metatranscriptomes, and viromes.

| **IMG #** | **NCBI BioProject** | **NCBI Biosample** | **SRA #** | **Base Pairs** | **Gene count** | **File** | **Raw Reads** | **L50** | **N50** | **Collection** | **rate** | **Day** | **GWC (%)** |
|---|---|---|---|---|---|---|---|---|---|---|---|---|---|
| 3300078552 | PRJNA1407010 | SAMN54876631 | SRR41001223 | 228815720 | 433537 | MG_S3_fast_16O_12C_1 | 140741630 | 290339 | 489 | S3 | fast | 125 | 4 |
| 3300078553 | PRJNA1407181 | SAMN54876633 | SRR41001235 | 268128760 | 506127 | MG_S3_fast_16O_12C_2 | 158046600 | 365140 | 474 | S3 | fast | 125 | 3.875969 |
| 3300078554 | PRJNA1407180 | SAMN54876630 | SRR41001237 | 270920174 | 505333 | MG_S3_fast_16O_12C_3 | 159605036 | 331304 | 492 | S3 | fast | 125 | 3.759399 |
| 3300078593 | PRJNA1406905 | SAMN54880104 | SRR41001236 | 276061575 | 524096 | MG_S3_fast_16O_12C_4 | 160826878 | 369043 | 478 | S3 | fast | 125 | 4.222222 |
| 3300078478 | PRJNA1407269 | SAMN54880103 | SRR41001243 | 396580029 | 741189 | MG_S3_slow_16O_12C_1 | 187615146 | 479094 | 494 | S3 | slow | 167 | 3.350516 |
| 3300078385 | PRJNA1407011 | SAMN54876746 | SRR41001242 | 155337622 | 295939 | MG_S3_slow_16O_12C_2 | 118741968 | 196013 | 491 | S3 | slow | 167 | 5.526316 |
| 3300078555 | PRJNA1407178 | SAMN54876603 | SRR41001302 | 272710942 | 505107 | MG_S3_slow_16O_12C_3 | 141089946 | 311435 | 504 | S3 | slow | 167 | 3.084833 |
| 3300078556 | PRJNA1406971 | SAMN54879620 | SRR41001295 | 233365050 | 449636 | MG_S3_slow_16O_12C_4 | 138609616 | 407852 | 436 | S3 | slow | 167 | 4.627249 |
| 3300078475 | PRJNA1407170 | SAMN54876677 | SRR41001212 | 336377622 | 629251 | MG_T0_initial_16O_12C_1 | 173803874 | 376585 | 509 | T0 | initial | 0 | 20.981742 |
| 3300078384 | PRJNA1406871 | SAMN54877860 | SRR41001129 | 203844818 | 389484 | MG_T0_initial_16O_12C_2 | 134980046 | 276235 | 478 | T0 | initial | 0 | 19.093567 |
| 3300078476 | PRJNA1407271 | SAMN54876602 | SRR41001222 | 398072020 | 728444 | MG_T0_initial_16O_12C_3 | 181871284 | 422691 | 511 | T0 | initial | 0 | 21.642364 |
| 3300078477 | PRJNA1411071 | SAMN54879621 | SRR41001221 | 370543272 | 688478 | MG_T0_initial_16O_12C_4 | 183737756 | 431766 | 498 | T0 | initial | 0 | 22.439171 |
| 3300084736 | PRJNA1466356 | SAMN60128533 | SRR38672716 | 303456164 | 1013419 | MT_DDF15B_fast_16O_12C_1 | 92746010 | 378043 | 285 | DDF15B | fast | 26 | 10.167646 |
| 3300084737 | PRJNA1466497 | SAMN60121621 | SRR38672727 | 271286585 | 916626 | MT_DDF15B_fast_16O_12C_2 | 94010380 | 357542 | 282 | DDF15B | fast | 26 | 6.564365 |
| 3300084738 | PRJNA1466358 | SAMN60112355 | SRR38672723 | 297724320 | 1006202 | MT_DDF15B_fast_16O_12C_3 | 90160388 | 383502 | 283 | DDF15B | fast | 26 | 9.172164 |
| 3300084861 | PRJNA1466437 | SAMN60117459 | SRR38672728 | 284229711 | 966327 | MT_DDF15B_fast_16O_12C_4 | 102103432 | 385766 | 281 | DDF15B | fast | 26 | 10.231023 |
| 3300084735 | PRJNA1466436 | SAMN60121634 | SRR38672733 | 286703512 | 1007507 | MT_DDF15B_slow_16O_12C_2 | 97477850 | 406321 | 276 | DDF15B | slow | 26 | 17.310771 |
| 3300084734 | PRJNA1466463 | SAMN60092956 | SRR38672730 | 325544855 | 1108150 | MT_DDF15B_slow_16O_12C_3 | 110511498 | 417418 | 282 | DDF15B | slow | 26 | 14.074915 |
| 3300084757 | PRJNA1466375 | SAMN60103038 | SRR38672729 | 301200098 | 1013881 | MT_DDF15B_slow_16O_12C_4 | 88303664 | 383067 | 283 | DDF15B | slow | 26 | 15.384615 |
| 3300084655 | PRJNA1466384 | SAMN60078466 | SRR38672713 | 171141166 | 543187 | MT_DDFE_fast_16O_12C_1 | 93865070 | 193484 | 293 | DDFE | fast | 40 | 1.007557 |
| 3300084693 | PRJNA1466493 | SAMN60114853 | SRR38672714 | 184068438 | 599514 | MT_DDFE_fast_16O_12C_2 | 86649200 | 225156 | 287 | DDFE | fast | 40 | 4.3257 |
| 3300084656 | PRJNA1466494 | SAMN60121640 | SRR38672718 | 175690333 | 547359 | MT_DDFE_fast_16O_12C_3 | 84880790 | 188147 | 301 | DDFE | fast | 40 | 6.896552 |
| 3300084741 | PRJNA1466360 | SAMN60087236 | SRR38672715 | 207097962 | 702871 | MT_DDFE_fast_16O_12C_4 | 92698488 | 293809 | 279 | DDFE | fast | 40 | 4.615385 |
| 3300084742 | PRJNA1466383 | SAMN60097560 | SRR38672717 | 255243701 | 869381 | MT_DDFE_slow_16O_12C_1 | 99536310 | 334795 | 281 | DDFE | slow | 40 | 12.742382 |
| 3300084758 | PRJNA1466359 | SAMN60084851 | SRR38672720 | 279201997 | 977566 | MT_DDFE_slow_16O_12C_2 | 90157414 | 394637 | 277 | DDFE | slow | 40 | 14.640884 |
| 3300084743 | PRJNA1466439 | SAMN60112094 | SRR38672704 | 371228029 | 1242385 | MT_DDFE_slow_16O_12C_3 | 135970268 | 460921 | 285 | DDFE | slow | 40 | 10.25641 |
| 3300084744 | PRJNA1466465 | SAMN60121630 | SRR38672703 | 304759993 | 1000568 | MT_DDFE_slow_16O_12C_4 | 104918416 | 353659 | 289 | DDFE | slow | 40 | 10.344828 |
| 3300084691 | PRJNA1466495 | SAMN60106831 | SRR38672726 | 148034005 | 492243 | MT_DDS15B_slow_16O_12C_1 | 92538726 | 189629 | 284 | DDS15B | slow | 55 | 8.378378 |
| 3300084739 | PRJNA1466416 | SAMN60124432 | SRR38672725 | 247335995 | 808691 | MT_DDS15B_slow_16O_12C_2 | 101755118 | 295868 | 288 | DDS15B | slow | 55 | 10.408922 |
| 3300084740 | PRJNA1466464 | SAMN60092952 | SRR38672724 | 265823656 | 888348 | MT_DDS15B_slow_16O_12C_3 | 106731064 | 325444 | 285 | DDS15B | slow | 55 | 10.928962 |
| 3300084692 | PRJNA1466438 | SAMN60139872 | SRR38672721 | 242213392 | 821375 | MT_DDS15B_slow_16O_12C_4 | 81151530 | 317880 | 282 | DDS15B | slow | 55 | 9.23913 |
| 3300084745 | PRJNA1466386 | SAMN60121617 | SRR38672710 | 167042813 | 531440 | MT_DDSE_slow_16O_12C_1 | 98129106 | 198169 | 288 | DDSE | slow | 83 | 4.081633 |
| 3300084746 | PRJNA1466490 | SAMN60106829 | SRR38672711 | 135400762 | 434891 | MT_DDSE_slow_16O_12C_2 | 71231918 | 161543 | 288 | DDSE | slow | 83 | 4.497355 |
| 3300084747 | PRJNA1466440 | SAMN60097561 | SRR38672707 | 121635130 | 396357 | MT_DDSE_slow_16O_12C_3 | 55920418 | 156634 | 282 | DDSE | slow | 83 | 5.541562 |
| 3300084748 | PRJNA1466385 | SAMN60095274 | SRR38672700 | 190433429 | 614887 | MT_DDSE_slow_16O_12C_4 | 88790000 | 228662 | 288 | DDSE | slow | 83 | 7.157895 |
| 3300084749 | PRJNA1466468 | SAMN60095276 | SRR38672705 | 186268710 | 621142 | MT_S1_fast_16O_12C_1 | 91621646 | 254007 | 280 | S1 | fast | 55 | 3.460208 |
| 3300084750 | PRJNA1466466 | SAMN60135126 | SRR38672712 | 165689636 | 515978 | MT_S1_fast_16O_12C_2 | 89289634 | 181745 | 299 | S1 | fast | 55 | 1.045296 |
| 3300084694 | PRJNA1466387 | SAMN60119770 | SRR38672709 | 210709296 | 682215 | MT_S1_fast_16O_12C_3 | 107241228 | 254280 | 289 | S1 | fast | 55 | 2.564103 |
| 3300084657 | PRJNA1466441 | SAMN60112099 | SRR38672708 | 184937426 | 605566 | MT_S1_fast_16O_12C_4 | 81312114 | 234895 | 285 | S1 | fast | 55 | 4.37018 |
| 3300084658 | PRJNA1466405 | SAMN60119776 | SRR38672706 | 101510306 | 337771 | MT_S1_slow_16O_12C_1 | 42139560 | 132465 | 281 | S1 | slow | 97 | 3.706468 |
| 3300084751 | PRJNA1466388 | SAMN60119768 | SRR38672701 | 216340216 | 709587 | MT_S1_slow_16O_12C_2 | 125457944 | 267106 | 286 | S1 | slow | 97 | 6.015228 |
| 3300084659 | PRJNA1466492 | SAMN60121619 | SRR38672435 | 72336151 | 233670 | MT_S1_slow_16O_12C_3 | 34591768 | 84734 | 289 | S1 | slow | 97 | 4.910486 |
| 3300084695 | PRJNA1466481 | SAMN60128538 | SRR38672439 | 181682926 | 592462 | MT_S1_slow_16O_12C_4 | 92297564 | 229770 | 285 | S1 | slow | 97 | 4.534005 |
| 3300084660 | PRJNA1466361 | SAMN60117455 | SRR38672440 | 150783810 | 485943 | MT_S2_fast_16O_12C_1 | 78607670 | 175621 | 290 | S2 | fast | 83 | 4.750594 |
| 3300084696 | PRJNA1466389 | SAMN60121615 | SRR38672441 | 194559307 | 621722 | MT_S2_fast_16O_12C_2 | 89053722 | 236611 | 289 | S2 | fast | 83 | 3.332479 |
| 3300084697 | PRJNA1466362 | SAMN60112091 | SRR38672436 | 164982266 | 515597 | MT_S2_fast_16O_12C_3 | 95314134 | 181818 | 296 | S2 | fast | 83 | 3.941909 |
| 3300084796 | PRJNA1466467 | SAMN60092954 | SRR38672442 | 139210184 | 447370 | MT_S2_fast_16O_12C_4 | 63757010 | 157236 | 293 | S2 | fast | 83 | 3.941395 |
| 3300084840 | PRJNA1466475 | SAMN60135130 | SRR38672438 | 122280221 | 389806 | MT_S2_slow_16O_12C_1 | 72834820 | 137675 | 291 | S2 | slow | 125 | 5.83501 |
| 3300084752 | PRJNA1466390 | SAMN60117451 | SRR38672437 | 187473695 | 612224 | MT_S2_slow_16O_12C_2 | 102984264 | 237823 | 283 | S2 | slow | 125 | 3.744493 |
| 3300084698 | PRJNA1466477 | SAMN60121628 | SRR38672431 | 131664298 | 422994 | MT_S2_slow_16O_12C_3 | 69633854 | 156478 | 288 | S2 | slow | 125 | 5.039788 |
| 3300084753 | PRJNA1466417 | SAMN60135124 | SRR38672434 | 143056518 | 460563 | MT_S2_slow_16O_12C_4 | 76177848 | 170167 | 288 | S2 | slow | 125 | 4.040404 |
| 3300084754 | PRJNA1466391 | SAMN60109665 | SRR38672432 | 135917635 | 460953 | MT_S3_fast_16O_12C_1 | 63588192 | 181753 | 281 | S3 | fast | 125 | 4 |
| 3300084699 | PRJNA1466469 | SAMN60109667 | SRR38672430 | 160705983 | 530377 | MT_S3_fast_16O_12C_2 | 102825496 | 206428 | 284 | S3 | fast | 125 | 3.875969 |
| 3300084841 | PRJNA1466482 | SAMN60121638 | SRR38672428 | 148755788 | 474018 | MT_S3_fast_16O_12C_3 | 93879916 | 173161 | 288 | S3 | fast | 125 | 3.759399 |
| 3300084842 | PRJNA1466393 | SAMN60112086 | SRR38672433 | 166557584 | 570746 | MT_S3_fast_16O_12C_4 | 81110014 | 247996 | 273 | S3 | fast | 125 | 4.222222 |
| 3300084843 | PRJNA1466363 | SAMN60080721 | SRR38672429 | 135727198 | 437624 | MT_S3_slow_16O_12C_1 | 77571866 | 165082 | 285 | S3 | slow | 167 | 3.350516 |
| 3300084844 | PRJNA1466364 | SAMN60083328 | SRR38672426 | 132553564 | 421827 | MT_S3_slow_16O_12C_2 | 78310264 | 154237 | 289 | S3 | slow | 167 | 5.526316 |
| 3300084845 | PRJNA1466334 | SAMN60080719 | SRR38672424 | 151720225 | 513830 | MT_S3_slow_16O_12C_3 | 84851078 | 224151 | 274 | S3 | slow | 167 | 3.084833 |
| 3300084846 | PRJNA1466418 | SAMN60132609 | SRR38672317 | 135784162 | 461534 | MT_S3_slow_16O_12C_4 | 87878644 | 205525 | 273 | S3 | slow | 167 | 4.627249 |
| 3300084689 | PRJNA1466434 | SAMN60117462 | SRR38672734 | 332225471 | 1134906 | MT_T0_initial_16O_12C_1 | 69486542 | 426487 | 282 | T0 | initial | 0 | 20.981742 |
| 3300084690 | PRJNA1466404 | SAMN60083326 | SRR38672731 | 451594053 | 1577075 | MT_T0_initial_16O_12C_2 | 99602328 | 625704 | 278 | T0 | initial | 0 | 19.093567 |
| 3300084580 | PRJNA1466501 | SAMN60106834 | SRR38672719 | 340669196 | 1195003 | MT_T0_initial_16O_12C_3 | 93388318 | 480819 | 277 | T0 | initial | 0 | 21.642364 |
| 3300084581 | PRJNA1466357 | SAMN60124428 | SRR38672722 | 281633982 | 980653 | MT_T0_initial_16O_12C_4 | 89438926 | 392040 | 277 | T0 | initial | 0 | 22.439171 |
| 3300078409 | PRJNA1466335 | SAMN60078464 | SRR38672425 | 326883592 | 892404 | V_DDF15B_fast_16O_12C_2 | NA | NA | NA | DDF15B | fast | 26 | 6.564365 |
| 3300078410 | PRJNA1412096 | SAMN54877178 | SRR41001090 | 347305967 | 938130 | V_DDF15B_fast_16O_12C_3 | NA | NA | NA | DDF15B | fast | 26 | 9.172164 |
| 3300077828 | PRJNA1407607 | SAMN54876747 | SRR41001092 | 316348959 | 866929 | V_DDF15B_fast_16O_12C_4 | 93037572 | 119574 | 570 | DDF15B | fast | 26 | 10.231023 |
| 3300078407 | PRJNA1411583 | SAMN54876632 | SRR41001089 | 374298546 | 992458 | V_DDF15B_slow_16O_12C_1 | 95031936 | 123933 | 625 | DDF15B | slow | 26 | 17.214434 |
| 3300077827 | PRJNA1408559 | SAMN54877018 | SRR41001088 | 323645556 | 887755 | V_DDF15B_slow_16O_12C_2 | 97497412 | 126937 | 556 | DDF15B | slow | 26 | 17.310771 |
| 3300078458 | PRJNA1411792 | SAMN54877864 | SRR41001091 | 407747727 | 1077896 | V_DDF15B_slow_16O_12C_3 | 80285226 | 132463 | 634 | DDF15B | slow | 26 | 14.074915 |
| 3300078408 | PRJNA1407012 | SAMN54877177 | SRR41001093 | 306503934 | 849379 | V_DDF15B_slow_16O_12C_4 | 78663506 | 118706 | 557 | DDF15B | slow | 26 | 15.384615 |
| 3300077830 | PRJNA1407169 | SAMN54878267 | SRR41001128 | 268972710 | 735703 | V_DDFE_fast_16O_12C_1 | 93313056 | 84210 | 654 | DDFE | fast | 40 | 1.007557 |
| 3300078413 | PRJNA1406873 | SAMN54876674 | SRR41001101 | 339626218 | 917941 | V_DDFE_fast_16O_12C_2 | 83828652 | 98478 | 692 | DDFE | fast | 40 | 4.3257 |
| 3300081142 | PRJNA1466459 | SAMN60089025 | SRR38672314 | 245577696 | 612853 | V_DDFE_fast_16O_12C_3 | 131626118 | 41070 | 1,101 | DDFE | fast | 40 | 6.896552 |
| 3300081143 | PRJNA1466460 | SAMN60135123 | SRR38672311 | 280466553 | 690375 | V_DDFE_fast_16O_12C_4 | NA | NA | NA | DDFE | fast | 40 | 4.615385 |
| 3300081144 | PRJNA1466337 | SAMN60078468 | SRR38672310 | 210886200 | 521900 | V_DDFE_slow_16O_12C_1 | NA | NA | NA | DDFE | slow | 40 | 12.742382 |
| 3300081145 | PRJNA1466342 | SAMN60106823 | SRR38672309 | 199949737 | 485427 | V_DDFE_slow_16O_12C_2 | NA | NA | NA | DDFE | slow | 40 | 14.640884 |
| 3300081146 | PRJNA1466394 | SAMN60114842 | SRR38672312 | 256353225 | 611620 | V_DDFE_slow_16O_12C_3 | 141498714 | 46801 | 1,019 | DDFE | slow | 40 | 10.25641 |
| 3300078411 | PRJNA1407168 | SAMN54877019 | SRR41001100 | 313683845 | 853635 | V_DDS15B_slow_16O_12C_1 | 91518842 | 103306 | 628 | DDS15B | slow | 55 | 8.378378 |
| 3300078412 | PRJNA1466478 | SAMN60121624 | SRR38672315 | 326020125 | 876973 | V_DDS15B_slow_16O_12C_2 | NA | NA | NA | DDS15B | slow | 55 | 10.408922 |
| 3300081141 | PRJNA1466392 | SAMN60114849 | SRR38672316 | 361923503 | 860661 | V_DDS15B_slow_16O_12C_3 | 121313254 | 51542 | 1,278 | DDS15B | slow | 55 | 10.928962 |
| 3300081140 | PRJNA1466336 | SAMN60089021 | SRR38672313 | 316009527 | 752627 | V_DDS15B_slow_16O_12C_4 | 114341810 | 43475 | 1,294 | DDS15B | slow | 55 | 9.23913 |
| 3300081215 | PRJNA1466452 | SAMN60087242 | SRR38671306 | 287471449 | 695842 | V_DDSE_slow_16O_12C_1 | 117216914 | 39892 | 1,312 | DDSE | slow | 83 | 4.081633 |
| 3300081148 | PRJNA1466450 | SAMN60106825 | SRR38671307 | 223427284 | 551241 | V_DDSE_slow_16O_12C_2 | 128926300 | 35368 | 1,141 | DDSE | slow | 83 | 4.497355 |
| 3300081149 | PRJNA1466338 | SAMN60106821 | SRR38671305 | 292565275 | 717377 | V_DDSE_slow_16O_12C_3 | 150468158 | 43129 | 1,214 | DDSE | slow | 83 | 5.541562 |
| 3300081150 | PRJNA1466396 | SAMN60103036 | SRR38671303 | 186683056 | 464725 | V_DDSE_slow_16O_12C_4 | 123739308 | 32275 | 1,062 | DDSE | slow | 83 | 7.157895 |
| 3300081151 | PRJNA1466444 | SAMN60131079 | SRR38671304 | 156186834 | 390006 | V_S1_fast_16O_12C_1 | 112673708 | 26978 | 1,062 | S1 | fast | 55 | 3.460208 |
| 3300081156 | PRJNA1466445 | SAMN60100947 | SRR38671302 | 195610284 | 482294 | V_S1_fast_16O_12C_2 | 119189262 | 31223 | 1,137 | S1 | fast | 55 | 1.045296 |
| 3300081157 | PRJNA1466343 | SAMN60078459 | SRR38671300 | 217166196 | 535069 | V_S1_fast_16O_12C_3 | NA | NA | NA | S1 | fast | 55 | 2.564103 |
| 3300081158 | PRJNA1466397 | SAMN60103034 | SRR38671301 | 256250586 | 620579 | V_S1_fast_16O_12C_4 | 111644744 | 36280 | 1,269 | S1 | fast | 55 | 4.37018 |
| 3300081159 | PRJNA1466420 | SAMN60089027 | SRR38671299 | 303742080 | 728648 | V_S1_slow_16O_12C_1 | NA | NA | NA | S1 | slow | 97 | 3.706468 |
| 3300081160 | PRJNA1466376 | SAMN60100944 | SRR38671298 | 308182078 | 738799 | V_S1_slow_16O_12C_2 | 110774614 | 39291 | 1,399 | S1 | slow | 97 | 6.015228 |
| 3300081173 | PRJNA1466344 | SAMN60100941 | SRR38671297 | 248389653 | 605066 | V_S1_slow_16O_12C_3 | 101354570 | 35685 | 1,260 | S1 | slow | 97 | 4.910486 |
| 3300081161 | PRJNA1466419 | SAMN60132611 | SRR38671296 | 159241347 | 400874 | V_S1_slow_16O_12C_4 | 114573954 | 30004 | 1,007 | S1 | slow | 97 | 4.534005 |
| 3300081174 | PRJNA1466398 | SAMN60084852 | SRR38671292 | 312758606 | 747066 | V_S2_fast_16O_12C_1 | 107115602 | 39221 | 1,429 | S2 | fast | 83 | 4.750594 |
| 3300081175 | PRJNA1466345 | SAMN60095271 | SRR38671293 | 239924305 | 582351 | V_S2_fast_16O_12C_2 | 93217108 | 33306 | 1,306 | S2 | fast | 83 | 3.332479 |
| 3300081176 | PRJNA1466340 | SAMN60097559 | SRR38671295 | 12442400 | 25844 | V_S2_fast_16O_12C_3 | 307095914 | 97 | 2,438 | S2 | fast | 83 | 3.941909 |
| 3300081177 | PRJNA1466408 | SAMN60087238 | SRR38671287 | 227724084 | 559891 | V_S2_slow_16O_12C_1 | 87588270 | 34601 | 1,196 | S2 | slow | 125 | 5.83501 |
| 3300081178 | PRJNA1466346 | SAMN60097558 | SRR38671284 | 219234623 | 537243 | V_S2_slow_16O_12C_2 | 81759658 | 31475 | 1,258 | S2 | slow | 125 | 3.744493 |
| 3300081179 | PRJNA1466421 | SAMN60092949 | SRR38671281 | 265614139 | 647996 | V_S2_slow_16O_12C_3 | NA | NA | NA | S2 | slow | 125 | 5.039788 |
| 3300081180 | PRJNA1466395 | SAMN60092945 | SRR38671277 | 147130728 | 367914 | V_S2_slow_16O_12C_4 | NA | NA | NA | S2 | slow | 125 | 4.040404 |
| 3300081200 | PRJNA1466406 | SAMN60089019 | SRR38671270 | 307050346 | 742691 | V_S3_fast_16O_12C_1 | 131181774 | 39815 | 1,366 | S3 | fast | 125 | 4 |
| 3300081201 | PRJNA1466400 | SAMN60078457 | SRR38671268 | 315526376 | 772809 | V_S3_fast_16O_12C_2 | NA | NA | NA | S3 | fast | 125 | 3.875969 |
| 3300081202 | PRJNA1466399 | SAMN60092947 | SRR38671267 | 262675457 | 642783 | V_S3_fast_16O_12C_3 | NA | NA | NA | S3 | fast | 125 | 3.759399 |
| 3300081203 | PRJNA1466378 | SAMN60095266 | SRR38671264 | 248848112 | 607176 | V_S3_fast_16O_12C_4 | 107851772 | 34924 | 1,266 | S3 | fast | 125 | 4.222222 |
| 3300081204 | PRJNA1466377 | SAMN60089015 | SRR38671235 | 321775029 | 782308 | V_S3_slow_16O_12C_1 | 147334482 | 43861 | 1,301 | S3 | slow | 167 | 3.350516 |
| 3300081181 | PRJNA1466347 | SAMN60089013 | SRR38671232 | 6088894 | 6446 | V_S3_slow_16O_12C_2 | 29692142 | 72 | 24,429 | S3 | slow | 167 | 5.526316 |
| 3300081205 | PRJNA1466348 | SAMN60087233 | SRR38671234 | 222075351 | 549250 | V_S3_slow_16O_12C_3 | 126210612 | 34353 | 1,175 | S3 | slow | 167 | 3.084833 |
| 3300081206 | PRJNA1466349 | SAMN60083321 | SRR38671231 | 196779678 | 485607 | V_S3_slow_16O_12C_4 | NA | NA | NA | S3 | slow | 167 | 4.627249 |
| 3300077829 | PRJNA1411984 | SAMN54878652 | SRR41001008 | 221291267 | 610769 | V_T0_initial_16O_12C_1 | 137477670 | 87255 | 561 | T0 | initial | 0 | 20.981742 |
| 3300078405 | PRJNA1407391 | SAMN54876676 | SRR41001009 | 327661048 | 876330 | V_T0_initial_16O_12C_2 | 83742356 | 117173 | 601 | T0 | initial | 0 | 19.093567 |
| 3300077826 | PRJNA1412339 | SAMN54877774 | SRR41001061 | 367397736 | 990192 | V_T0_initial_16O_12C_3 | 83786098 | 130973 | 598 | T0 | initial | 0 | 21.642364 |
| 3300078406 | PRJNA1407398 | SAMN54876879 | SRR41001060 | 358675906 | 973926 | V_T0_initial_16O_12C_4 | 89300246 | 143381 | 549 | T0 | initial | 0 | 22.439171 |

Soils were dried to 4% GWC over either 6 or 12 weeks by controlling the rate of flow through the microcosms. After the soils reached the target soil moisture, intact microcosms were transferred to a static chamber comprised of a 0.95 L mason jar containing a scintillation vial containing 2 mL of water (Fig. 1C). Soils were destructively harvested at five stages (Fig. 1D): when each drying treatment reached approximately 8.5% GWC; when each treatment reached approximately 4% GWC, and after 2, 6, and 12 weeks of incubation at approximately 4% GWC. Because fast- and slow-drying treatments reached equivalent GWC values on different calendar dates, harvest timing is reported both as treatment-specific days since dry-down began and realized GWC. The collection naming convention (Fig. 1D and Table 1), is as follows: DDF15B for samples collected before the fast dry down reached −15 bar (8.5% GWC); DDS15B for samples collected before the slow dry down reached −15 bar (8.5% GWC); DDFE for samples collected when the fast dry down reached the target 4% GWC; DDSE for samples collected when the slow dry down reached the target 4% GWC; S1 for samples collected at 2 weeks of static incubation at 4% GWC; S2 for samples collected at 6 weeks of static incubation at 4% GWC and; S3 for samples collected at 12 weeks of static incubation at 4% GWC. The file naming convention (Fig. 1D and Table 1) represents the following:

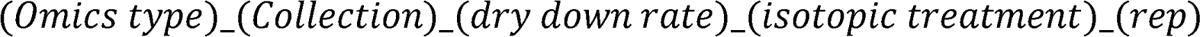

Where Omics type can be MT, MG, and V for metatranscriptomes, metagenomes, and viromes, respectively; dry down rate is either fast or slow; and isotopic treatment is 16O and either 12C or 13C. An 18O treatment was featured in the original experimental design, but not included in this analysis.

At each collection point, 4 replicate microcosms were destructively harvested. Each harvested sample was homogenized before subsampling with part of each sample being frozen in liquid N_2_ for downstream analyses. A portion of each flash-frozen sample was sent to the Environmental Molecular Sciences Laboratory (EMSL) at Pacific Northwest National Lab (PNNL; Richland, WA, USA) for molecular analyses (Methods section 3) and another portion preserved for nucleic acid extraction and sequencing (Methods section 2) by the Department of Energy Joint Genome Institute (DOE JGI; Berkeley, CA, USA).

### 2. Sequencing

#### 2.1 Nucleic Acid Extraction

DNA was extracted from 0.5 g of soil using the DNEasy Powersoil Pro Kit (Qiagen) and RNA from 1.5 g of soil with the RNEasy Powersoil Pro Kit (Qiagen) according to manufacturer instructions. Quality was assessed on a Nanodrop Lite Spectrophotometer (Thermo Fisher Scientific Inc) and quantity on a Qubit Flex Fluorometer (Invitrogen). DNA from the viral-size fraction was extracted following protocols adapted from Trubl et al. ^21,22^, as detailed in Supplemental Protocol 1.

#### 2.2 Sequencing

DNA, RNA, and viral-size-fraction DNA samples were transferred to the Department of Energy Joint Genome Institute (DOE JGI; Berkeley, CA, USA) for library preparation and Illumina sequencing.

##### 2.2.1 Metatranscriptomic sequencing

Plate-based RNA sample prep was performed on the PerkinElmer Sciclone NGS robotic liquid handling system using the QIAseq FastSelect 5S/16S/23S, rRNA Plant, rRNA Yeast and custom rRNA Algae depletion Kits (Qiagen) with RNA blocking oligo technology to block and remove rRNA from 100ng of total RNA input. An Illumina sequencing library is then created from the fragmented and rRNA-depleted RNA using the Illumina TruSeq Stranded Total RNA HT sample prep kit following the protocol outlined by Illumina in their user guide: https://support.illumina.com/sequencing/sequencing_kits/truseq-stranded-total-rna.html and with 14 cycles of PCR for library amplification. The prepared libraries were then quantified using KAPA Illumina library quantification kit (Roche) and run on a LightCycler 480 real-time PCR instrument (Roche). The quantified libraries were then multiplexed and the pool of libraries was then prepared for sequencing on the Illumina NovaSeq X Plus using NovaSeq X v1 reagent kits (Illumina), 25B flow cell (Illumina), and following a 2×150 indexed run recipe.

##### 2.2.2 Metagenomic sequencing

Plate-based DNA library preparation for Illumina sequencing was performed on the Hamilton Vantage robotic liquid handling system using Kapa Biosystems HyperPrep library preparation kit (Roche). 200 ng of Genomic sample DNA was sheared to 600 bp using a Covaris LE220 focused-ultrasonicator. The sheared DNA fragments were size selected by double-SPRI using TotalPure NGS beads (Omega Bio-tek) and then the selected fragments were end-repaired, A-tailed, and ligated with Illumina compatible unique dual-index sequencing adaptors (Perkin Elmer). The prepared libraries were then quantified using KAPA Illumina library quantification kit (Roche) and run on a LightCycler 480 real-time PCR instrument (Roche). The quantified libraries were then multiplexed and the pool of libraries was then prepared for sequencing on the Illumina NovaSeq X Plus using NovaSeq X v1 reagent kits (Illumina), 25B flow cell (Illumina), and following a 2×150 indexed run recipe.

##### 2.2.3 Viromic sequencing

An input of up to 1 ng of denatured DNA is sheared around 400-600bp using the LE220-plus Focused-ultrasonicator (Covaris) and size-selected for >300 bp using Mag-Bind Total Pure NGS beads (Omega Bio-tek). A ssDNA library is generated using SRSLY PicoPlus NGS Library Prep Kit (Claret Biosciences) and with JGI indexed primers (IDT), the sample is enriched using 12-18 cycles of PCR. The prepared libraries were then quantified using KAPA Illumina library quantification kit (Roche) and run on a LightCycler 480 real-time PCR instrument (Roche). The quantified libraries were then multiplexed and the pool of libraries was then prepared for sequencing on the Illumina NovaSeq X Plus using NovaSeq X v1 reagent kits (Illumina), 25B flow cell (Illumina), and following a 2×150 indexed run recipe, or on the Illumina NovaSeq 6000 sequencing platform using NovaSeq XP v1.5 reagent kits (Illumina), S4 flow cell, following a 2×150 indexed run recipe.

#### 2.3 Sequencing Data Processing

Raw reads were trimmed and QC filtered using BBTools v. 38.90 ^23^. Metagenomic and viromic short reads were assembled into contiguous sequences using metaSpades ^24^ v. 3.15.2 (spades.py -m 2000 -k 33,55,77,99,127), and metatranscriptomic short reads with rnaspades ^24,25^ v. 4.0.0 with default parameters. QC-filtered reads were then mapped to assemblies using bbmap v. 38.86 (with option ambiguous=random). Contiguous sequences were run through the IMG/M pipeline v. 5.2.2 (metatranscriptomes) and v. 5.2.1 (metagenomes and viromes) ^26^.

### 3. Molecular Analyses

#### 3.1 Sample Prep

Samples were prepared for downstream molecular analyses using either: a modified Folch ^27^ extraction as described in Protocol 6 in Tfaily et al. 2017 ^28^; or a metabolite, protein, and lipid extraction (MPLEx) as described in Nicora et al. 2018 ^29^. Folch extracts were then used in NMR and Fourier transform ion cyclotron resonance (FTICR) analyses; MPLEx extracts were used for NMR and LC-MS (generating lipidomes, metabolomes, proteomes).

#### 3.2 Fourier transform ion cyclotron resonance (FTICR)

Extracts from the modified Folch extraction were cleaned and concentrated using Agilent Bond Elut PPL cartridges (100mg, 3mL; Agilent, Santa Clara, CA), diluted 10:1 with Optima^TM^ H_2_O (Fisher Scientific), and then acidified using 37% HCl to pH of 2. Samples were then solid phase extracted following a modified protocol described by Dittmar et al (2008) ^30^. Samples were infused into a Bruker 12 Tesla SolariX XR ParaCell via an automated direct injection system at a flow rate of 4 μL/min, and coadded for 300 scans between 100mz to 1100mz (Q1 = 150mz, 4.2kV, 180C, funnel RF = 100 Vpp, TOF = 0.75ms, and Resolution = 798K @ 393.168mz).

#### 3.3 LC-MS analyses (Proteomes, lipidomes, metabolomes)

##### 3.3.1 Metabolomes

MPLEx extracts were analyzed using liquid chromatography-electrospray ionization tandem mass spectrometry (LC-ESI-MS/MS) using a Thermo Vanquish Flex UHPLC system interfaced with a Thermo QExactive HF mass spectrometer. Reverse-phase (RP) separation was conducted by injecting 5 µl of extract into a Thermo Hypersil GOLD column (2.1 × 150 mm, 3 μm particle size) with a column temperature of 40 °C and a flow rate of 400 μL min^-1^. Mobile phase A (Water with 0.1% formic acid) and B (ACN with 0.1% formic acid) were initially 90:10, respectively. The gradient method continued as follows: 0–2 min held at 90% A; 2–11 min 10% A; 11–12 min 10% A; 12–12.5 min held at 10% A with an increased flow rate to 500 μL min^-1^; 12.5-13.5 min at 90% A flow rate at 500 μL min^-1^; 13.5-14 min at 90% A flow rate at 500 μL min^-1^; 14-14.5 min at 90% A flow rate decrease flow rate to 400 μL min^-1^; 14.5-16 min held at 90% A. Hydrophilic interaction liquid chromatography (HILIC) separation was conducted by injecting 3 µl of extract into a ACQUITY UPLC BEH Amide column (2.1 × 100 mm, 1.7 μm particle size) with a column temperature of 50 °C and a flow rate of 300 μL min^-1^. Mobile phase A (5% ACN: 95% 10 mM NH_4_OAc in H_2_O with 0.05% NH_4_OH) and B (100% ACN with 0.05% NH_4_OH) were initially 5% and 95%, respectively at a flow rate of 300 μL min^-1^. The gradient method continued as follows: 0–6.0 min. 63% A; 6.0-7.0 min 63% A; 7.0–7.1 min 5% A. 7.1-7.2 min. 5% A with an increased flow rate of 500 μL min^-1^; 7.2–9.5 min held at 5% A. 9.5-9.7 min. 5% A with a decreased flow rate of 300 μL min^-1^; and 9.7–12.0 min held at 5% A.

Samples were analyzed in both positive and negative ionization modes using HCD (higher-energy collision dissociation). Full MS scan data were acquired at a resolving power of 120,000 full-width at half-maximum (FWHM) at *m/z* 200 with a scanning range of *m/z* 80–800. Data-dependent acquisition used to obtain product ion mass spectra (dd-MS2) were collected at a resolving power of 15,000 FWHM at *m/z* 200 and normalized collision energy of 20, 30 and 40 V.

For data generated, confident metabolite identifications were made using Thermo Compound Discoverer 3.3. For RP and HILIC positive and negative mode, spectra were aligned using an adaptive curve with a maximum of 0.3 or 0.6 RT shift respectively and a 3 ppm mass tolerance. Peaks were selected based on a minimum intensity of 1e6 and a chromatographic S/N of 3. Detected features were grouped based on a mass tolerance of 3ppm and a RT tolerance of 0.3. Features were then filtered out depending on the number of samples. Compounds were assigned based on Isotopic pattern, RT, MS1, and/or MS2. All identifications and integrated peaks were manually validated and exported for statistical analysis. Four levels of identification starting from the most to least confidence are provided: 1. Match with MS1, MS2, AND RT; 2. Match with MS2 only; 3. Match with MS1 and RT; 4. Match primarily with MS1 and partial MS2 match.

##### 3.3.2 Lipidomes

Extracted and dried lipids were resuspended in 100 μL of a solution containing 10% chloroform and 90% methanol. Ten microliters were loaded onto a guard column (Acquity UPLC CSH C18 VanGuard Pre-column, 130 Å, 1.7 μm, 2.1 mm × 5 mm, Waters). Lipid separation was performed using a reverse phase column (Acquity UPLC CSH C18 column, 130 Å, 1.7 μm, 3.0 mm × 150 mm, Waters) attached to a Waters Acquity UPLC H class system (Waters Corp), maintained at 50°C. The separation followed a 21-minute gradient using mobile phase A (acetonitrile:water, 40:60 v:v, with 10 mM ammonium acetate) and mobile phase B (acetonitrile:isopropanol, 10:90 v:v, with 10 mM ammonium acetate), at a flow rate of 300 μL/min and the following gradient profile (minutes, %B): 0, 40; 1, 62; 4, 66; 9, 78; 11, 87; 15, 99; 21, 99. Data acquisition was conducted on an Orbitrap Fusion Lumos mass spectrometer (Thermo Fisher Scientific) in both positive and negative ionization modes. MS1 scans covered the m/z range 200–2000 at a mass resolution of 120k. The four most intense parent ions were alternately selected for high-energy collision and collision-induced dissociation, with an activation Q value of 0.18 and normalized collision energy of 35 for collision-induced dissociation, and 30 for high-energy collision dissociation.

The PNNL-developed softaware LIQUID (Lipid Informed Quantitation and Identification) ^31^ was used for all lipid species identifications. This was achieved by importing LC-MS/MS raw data files and examining the diagnostic ion fragments and associated chain fragments in tandem mass spectra. The mass error of the measured precursor, isotopic profile, and extracted ion chromatogram (XIC) was also examined for determining lipid identifications. A target database comprised of identified lipid names, retention time, and observed M/Z was used to identify features across all LC-MS/MS runs by aligning and gap-filling the mass spectrometry data of individual sample runs. MZMine2 ^32^ was used to align and gap-fill all datasets by matching unidentified features to their corresponding identified features. In addition, peak intensities are exported for statistical analysis after all aligned features are manually verified.

##### 3.3.3 Proteomes

Proteomic samples were measured on a Q Exactive HF-X Hybrid Quadrupole-Orbitrap Mass Spectrometer (Thermo Scientific) paired with a Thermo Dionex Ultimate 3000 (Thermo Scientific). The trapping column was an in-house prepared 4 cm x 100 μm i.d., 5 μm Jupiter C2 column. Peptides were separated on a Waters AQ 1.7 μm analytical column (∼30 cm x 75 μm i.d.). Mobile phase A consisted of 0.1% formic acid in water, and phase B consisted of 0.1% formic acid in acetonitrile.

Protein search databases were constructed from predicted proteins from 12 draft grassland-soil metagenomes from JGI (Table 1). Four metagenomes were combined for each group: initial (T0; Ga0668561-Ga0668564), S3 fast drying (Ga0668565-Ga0668568) and S3 slow drying (Ga0668569-Ga0668572). Protein descriptions, KEGG orthology, enzyme classifications and gene-level taxonomy were incorporated from JGI annotations. Duplicate protein sequences were collapsed using Protein Digestion Simulator ^33^, with contaminant sequences included.

MS/MS spectra from 12 pooled samples (24 fractions per pool) were searched independently against each database using MS-GF+ ^34^. Two searches were performed per database: a partially tryptic search without modifications and a fully tryptic search allowing methionine oxidation, both with a 20-ppm precursor mass tolerance. The search workflow partitioned each FASTA into five parts and merged the results while retaining top-ranked matches. Results were imported into SQL Server and filtered using database-specific q-value thresholds of 0.00726 (T0), 0.00760 (FastDry) and 0.00740 (SlowDry), yielding approximately 1% reverse/total spectrum-match fractions before duplicate-search resolution. This filtering used the target-decoy approach ^35^. Prefixed decoy matches were removed, and overlapping search results were resolved by the lowest MS-GF+ spectral probability per dataset, scan and charge state, with job identifier used to break ties.

Peptides were mapped to proteins using Protein Coverage Summarizer ^36^. Protein assignment prioritized unique-peptide evidence, followed by observed peptide support and FASTA order. Peptides shared between multiple uniquely supported proteins were excluded from quantification. MASIC chromatographic peak areas (StatMomentsArea) ^37^ were linked to identifications by dataset and fragmentation scan and summed by sample and peptide across fractions. Peptide abundances were log_2_-transformed and normalized by mean central tendency in Inferno ^38^. Normalized peptide values were back-transformed and summed by protein, followed by log_2_ transformation and a second mean normalization. Spectral counts were also tabulated, and quality control used boxplots, sample correlations and principal component analysis.

Each pooled sample was compared with the baseline pool (P01). For proteins quantified in both samples, log_2_ ratios were calculated as baseline minus sample abundance and standardized by subtracting the mean ratio across proteins and dividing by its standard deviation. Approximate, unadjusted two-sided P values were obtained from a normal-distribution lookup table. Changes were flagged at |Z| >= 2 for proteins with more than one quantified peptide entry. Comparisons were also classified by detection and an empirical quantification threshold defined as the within-sample mean log2 protein abundance minus two standard deviations. Missing abundances were not imputed; proteins detected in only one sample were classified separately.

#### ## FT-ICR-MS data processing

Negative-electrospray FT-ICR-MS data from water and methanol extracts were processed separately. Peaks were exported using Bruker Compass DataAnalysis 5.0.203 at signal-to-noise ratio (S/N) >= 5. NOMSI filtering retained peaks at m/z 150-900 with S/N >= 7, absolute abundance >= 1,000 and resolving power >= 100,000.

Molecular formulas were assigned using Formularity ^39^ and its Compound Identification Algorithm (CIA) ^40^. Linear recalibration used the Hawkes_neg.ref reference list with starting and final tolerances of 2 and 0.1 ppm, respectively. Spectral alignment used a 1-ppm tolerance. Direct formula searches used WHOI_CIA_DB_2016_11_21.bin, a database mass limit of 600 Da and a 0.25-ppm formula-search tolerance. Relationship-based formula propagation was enabled with a maximum of three relationship gaps and a 0.00005-Da relationship-matching tolerance. Assignments considered singly charged [M-H]- and [M+Cl]- ions. CHO formulas were prioritized, followed by oxygen-containing formulas permitting up to two N atoms and one atom each of S and P; the displayed formula-scoring rule favored fewer N, S and P atoms and the lowest mass error.

Assignments from the separate formula and ion-type searches were consolidated into abundance matrices for each extraction solvent, retaining individual technical-replicate spectra. For poorly calibrated water-extract spectra, only peaks aligning with successfully calibrated spectra were retained. Formula-derived descriptors included double-bond equivalents, nominal oxidation state of carbon ^41^, aromaticity indices ^42^ and broad compositional classes.

#### 3.4 Solid-state and liquid-state NMR Metabolomics

NMR samples were generated by from drying approximately two-third of the metabolite layer from MPLEx, and resuspending in 200 µL of 0.5 mM DSS-d6 standard solution (99.8% D O, 0.1% NaN, Chenomx Inc.). Twenty mL of Modified Folch water-wash per sample was lyophilized to dryness (≈2 days). For Folch extracts, 20 mL of the water extract was lyophilized, resuspended in 1.5 mL Milli-Q water, clarified by centrifugation (12,000 rpm, 10 min, 4 °C), dried, and resuspended in 220 µL of the same DSS-d6 solution. In both cases, 200 µL was transferred to a 3 mm NMR tube.

1D ¹H NOESY spectra were acquired on a Bruker Neo spectrometer operating at 17.6 T (¹H ν of 750.24 MHz) and metabolites were identified and quantified as described by Caro et al. (2025)^43^. The protocol was modified as follows: 4 dummy scans preceded the 2,048 transients; FIDs were zero-filled to 262,144 points; spectra were processed in TopSpin 3.6.4 and MestReNova 15.0.1, with the water region excluded from integration; and metabolites were profiled in Chenomx NMR Suite 11 against the 750 MHz library, relative to the 500 µM DSS-d6 internal standard. Metabolites below the detection limit are reported as ND. For ¹³C-labeled samples, Chenomx concentrations reflect only the ¹²C isotopologue.

For the eleven ¹³C-labeled samples, one-bond ¹H–¹³C satellites were measured with DISPEL ^44^, using the four-stage interleaved pulse program eDISPEL_4stage_IL_PR from the Manchester NMR Methodology Group. This experiment yields a reference spectrum and a satellite-suppressed spectrum, and their difference contains only the satellites. Spectra were acquired with a spectral width of 21.0 ppm, an acquisition time of 4.16 s, and a relaxation delay of 3.0 s with low-power continuous-wave water presaturation; 4 dummy scans preceded 1,024 transients per spectrum. Difference spectra were generated in TopSpin, and line fitting was performed in MestReNova 15.0.1.

Central ¹H–¹²C peaks (reference spectrum) and ¹H–¹³C satellites (difference spectrum) were integrated in MestReNova using Multiplet Manager and Line Fitting. For each sample, metabolite, and reporter position, enrichment was expressed as R, the mean of the left and right satellite-to-central-peak area ratios. When only one satellite could be integrated, R was taken from that side alone. Values above the natural-abundance baseline (R = 0.0055 per side, i.e., 1.1% ¹³C) indicate tracer incorporation. Satellites that could not be reliably integrated are reported as NA.

## DATA RECORD

Raw data generated by EMSL can be found on the Science Central data portal (https://sc.emsl.pnnl.gov/) under Project 60447 (https://sc-data.emsl.pnnl.gov/?projectId=60447), which includes LC-MS (proteomes, lipidomes, metabolomes), FTICR, and NMR data. Processed molecular data can be found on figshare (10.6084/m9.figshare.34893111).

The Genomes OnLine Database (GOLD ^45^) was used for metadata and public repository registration for sequencing data, which can be found under study number <u>Gs0167044</u>. Sequencing data including raw reads, QC-filtered reads, assemblies, and annotations, can be found on the JGI Data Portal under the IDs listed in Table 1. Raw sequence data can additionally be found on NCBI under the accession numbers listed in Table 1. Summarized gene data can be accessed via the IMG/M database ^46^ under the IMG ID numbers in Table 1, or by searching for the GOLD study ID (Gs0167044).

## DATA VALIDATION

Extracted nucleic acid quality was assessed via Nanodrop Lite Spectrophotometer (Thermo Fisher Scientific Inc). For RNA samples, JGI performed rRNA depletion prior to sequencing using a QIAseq FastSelect kits (Qiagen): 5S/16S/23S, rRNA Plant, and rRNA Yeast. Sequencing data was bioinformatically filtered using BBTools to remove low-quality reads, common contaminants (human, cat, dog, mouse), adapters, and rRNA sequences. Sequencing and assembly metrics, including raw-read count, quality-filtered read count, proportion of reads mapped to assemblies, N50, L50, GC content, and percentage of genes assigned functional annotations can be found in Table 1 and Figure 3. Two viromics DNA assemblies, “V_S3_slow_16O_12C_2” and “V_S2_fast_16O_12C_3” had extremely low L50 values and high N50 values (Fig. 3A), indicating poor sample quality. These data are still available; however, we encourage that they be interpreted with caution.

**Figure 3:**
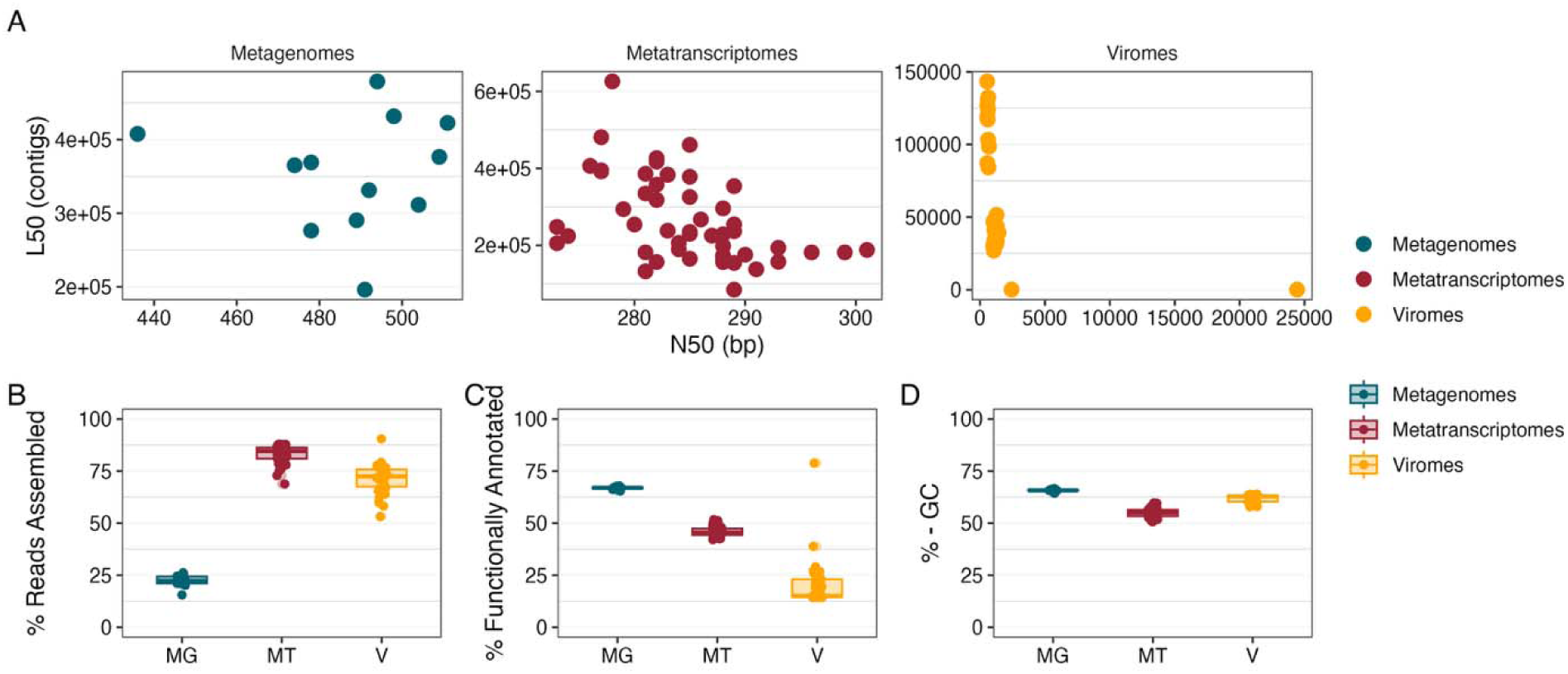
Summary statistics of metagenomes (MG), metatranscriptomes (MT), and viromes (V), including: **(A)** N50 and L50 values; **(B)** percentage of reads assembled; **(C)** percentage of genes with functional annotations; and **(D)** GC content (%).

## ACKNOWLEDGEMENTS

We would like to thank Irene Fernandez, Cinthia Silveira, and Alexa Nicolas for their help in sample harvesting; and Maggie Yuan, Leylen Miloslavich, Tasha Kayatsky, Tom Hessler, Megan Kan, and Kaitlin Creamer for their assistance in lab and greenhouse work. We would like to acknowledge that HREC sits on the traditional unceded home of the Shóqowa and Hopland people.

## AUTHOR CONTRIBUTIONS

SB and JPR funding acquisition. PFC, SJB, NG, KEM, NS, GT, MKF, and JPR were involved in project design. PFC and NG ran the experiment and extracted nucleic acids. GMA extracted viromic DNA. MH, RR, CW, ST, PH, SR, TR, CD, KL, IAC, NNI, NCK, TGdR, and EAE-F sequenced DNA and RNA and processed sequencing data. KJB, RC, EE, CHB, PML, VP, and KT processed molecular samples, and JMF assisted in data acquisition. PFC led the effort in writing the manuscript, and all authors contributed and edited the manuscript.

## FUNDING

This work was supported by the U.S. Department of Energy (DOE), Office of Biological and Environmental Research (BER), Genomic Science Program Lawrence Livermore National Laboratory (LLNL) ‘Microbes Persist’ Soil Microbiome Scientific Focus Area (award SCW1632 to J.P.R.), and a subaward to UC Berkeley (to M.K.F.). Sequencing was conducted at the Joint Genome Institute (JGI) and FTICR-MS, LC-MS, and NMR were done at the Pacific Northwest National Laboratory (PNNL) Environmental Molecular Science Laboratory (EMSL) via a DOE Facilities Integrating Collaborations for User Science (FICUS) award (#60447 to S.J.B.). Research at Lawrence Livermore National Laboratory was conducted under the auspices of the U.S. DOE under contract DE-AC52-07NA27344. A portion of this research was performed under the Facilities Integrating Collaborations for User Science (FICUS) program (proposal: 10.46936/fics.proj.2022.60447/60008583) and used resources at the DOE Joint Genome Institute (https://ror.org/04xm1d337) and the Environmental Molecular Sciences Laboratory (https://ror.org/04rc0xn13), which are DOE Office of Science User Facilities operated under Contract Nos. DE-AC02-05CH11231 (JGI) and DE-AC05-76RL01830 (EMSL).

## Notes

### Competing Interest Statement

The authors have declared no competing interest.

