## Supplemental Material for "A multi-omics dataset tracking the response of grassland soil microbial communities to dry-down"

**Supplemental Protocol 1: Virome Extraction**

**Day 1**

Wash Soil, Concentrate filtrate and DNase Treat Samples

1) Weigh 5 g of soil per 50 ml conical tube per sample.
2) Thaw out the 5 g samples in 4C deli fridge for 1 hour and return remaining soil to the -80C freezer. Turn on centrifuge to 4C.
3) Add 25 ml of 4C AKC’ buffer to supersaturate soil
4) Place horizontally on the shaker and shake at 400 rpm for 15 min at RT.
5) While waiting add 3 ml of 1x PBS with Tween to Amicon filters used in step 12
6) Alternate vortexing for 30 seconds and handshaking for 30 seconds. Repeat 3 times.
   a) Note: Use 2 vortexers to save time
7) Centrifuge tubes at 4,198 g for 10 min for swinging bucket rotor at 4°C to pellet soil
8) Pipet supernatant into a new pre-labeled 50 ml conical tube
9) Repeat steps 2–6 twice on the initial soil material for a total of three resuspensions. For the second add 15 ml of AKC’ buffer the third wash add 10 ml of AKC’
   a) Quickly vortex the tubes after adding additional AKC’ to resuspend prior to the horizontal shaking step
   b) For each 5 g sample, pool supernatants from each wash in a single tube; keep on ice or in a 4°C fridge when not actively using tubes.
10) Filter supernatant with a 0.22 um PES membrane vacuum filter

Note: Time can vary greatly depending on the amount of organics present in the sample

11) Centrifuge filters at 4198 *g* in swinging bucket rotor for 5 min; pour out PBS from reservoir and any left in filter
12) Add even amounts of sample to keep weights similar and centrifuge for 5 min at 4198 *g*; Empty filtrate and add more sample, increasing the centrifugation time as needed
    a) Note: Last spin can take up to 8 to 10 minutes to achieve desired volume
    b) Once all sample has been filtered with 250-500 µl retained on the filter
13) Wash the Amicon filter
    a) Add 750 ul desired amount of AKC’ to resuspend viruses
    b) Remove filter to vortex for 30 s
    c) Pipet resuspended viruses into a new collection tube
    d) repeat steps a-c twice more for a total of three resuspensions
14) Ending volume should be around 2.5 ml per tube
15) For 2.5 ml total volume add 7.1 ul of DNase/270 ul 10x DNase Rxn Buffer (1:40) and incubate at 37°C shaking for 30 min
    a) Note: Actual final volume may be more or less than 2.5 ml. To calculate the amount of DNase and DNase rxn buffer, divide the total sample by 9 to get total DNase/Rxn buffer needed. Then divide that amount by 39 to get the amount of DNase required for the 1:40 solution.

10X DNase Rxn Buffer

1 ml 1 M Tris-HCl, pH 7.5 (autoclaved or filter-sterilized stock)

250 μl 1 M MgCl2 (filter-sterilized stock)

50 μl 1 M CaCl2 (filter-sterilized stock)

8.7 ml Q-water (autoclaved)

16) Add DNase Stop Solution (20 mM EGTA pH 8.0) to an amount 0.5x that of the DNase rxn buffer and incubate at 65C for 20 min
    i) Note: Stop solution requires 10 minutes at 65°C. For the larger volume of liquid used, the sample required ~10 additional minutes to reach 65°C.
17) Hold overnight at 4C

**Day 2**

Iron Chloride Precipitation and Phenol:Chloroform extraction.

Notes:  Each sample will have roughly 3 ml total volume end of day 1. Divide the samples into 1 ml each. After the final precipitation step (step 26), the pellets will be resuspended and combined in 50 ul TE. This is done by resuspending the first pellet in 50 ul of TE. That 50 ul of TE plus DNA is used on the next tube. Continue this until the entire sample is combined.

1. Add 1 ml of the sample to 2 ml microcentrifuge tubes
2. Add iron chloride to each tube. Add the appropriate amount based on the iron chloride concentration. Invert 10 times to mix.
   a. Note: Make ~10 g/L FeCl_3_∙6H_2_O fresh every 2 weeks. Filter sterilize with 0.22 um filter prior to use. Calculate the amount of iron chloride required per ml of sample. Example: (10 g/L)(x ul)=(0.0484g/L)(1000 ul) x= 4.84 ul per ml of sample
3. Centrifuge at 16K rcf for 30 minutes at 4 C
   a. Make ascorbic EDTA during spin
   b. Ascorbic EDTA (pH 6-7): Combine equal parts 0.4M EDTA and 0.8M ascorbic acid, pH to 6-7 and sterilize with a 0.02 um filter. Store ascorbic acid and EDTA mix at room temperature. Discard ascorbic acid and EDTA mix after 48 hrs. The ascorbic acid is light sensitive and can go bad.
4. Discard supernatant and quick spin at 16K rcf for 30 seconds at 4°C. Remove any remaining liquid.
5. Dissolve the pellet in 20ul Ascorbic-EDTA buffer, mix until pellet dissolves (pipet and vortex).
6. Add 230 ul 1x TE Buffer (pH 8), mix well
7. Add 250ul Phenol:Chloroform:Isoamyl 25:24:1 (pH 8), hand shake for 1 minute
8. Incubate on ice for 20 minutes
   a. Handshake occasionally for 10 seconds (shook at least 5 time during incubation)
9. While incubating samples on ice, prepare 2 ml PLG tubes by centrifuging for 1 min at 16K rcf
10. Centrifuge at 16K rcf for 5 minutes
11. Transfer aqueous phase (top layer) to the 2.0 ml PLG tube
12. Add 250ul chloroform, mix well
13. Centrifuge at 16K rcf for 5 min
14. Transfer supernatant to a new 1.5 ml tube
15. Add 25 ul 3 M sodium acetate (pH 5.5) and 1.5ul glycoblue, mix
16. Add 250ul isopropanol, mix well
17. Incubate at -20C for at least 1 hr
18. Centrifuge at 16K rcf for 20 minutes at 4°C
19. Remove supernatant, avoiding pellet; Keep tubes on ice
20. Wash with 500ul of freshly made cold 70% ethanol
21. Centrifuge at 16K rcf for 5 minutes at 4°C
22. Remove supernatant, avoiding pellet
23. Centrifuge at 16K rcf for 1 minute at 4°C
24. Remove remaining ethanol with fine tipped pipet
25. Allow to dry for 10 minutes in pcr station (while on)
26. Resuspend all tubes in the sample set in 20 ul 10 mM Tris-HCl pH 8.0 total. Set aside 1 ul for quantification using the QuBit. Freeze remaining sample at -80°C
    a. Note: Resuspend the first pellet in 20 ul of TE. Use that 20 ul of TE plus DNA to resuspend the pellet in the next tube. In the event the pellets are no longer resuspending in the TE with gentle pipetting up and down, additional TE may be required.
27. For DNA quantification, follow the manufacturer’s protocol for using high sensitivity dsDNA for Qubit 2.0 machine
    a. Use 1 ul of sample to test DNA concentration

| **Supplies per sample** | **Supplies for 8 samples total** |
| --- | --- |
| Shaker – Day 1 |  |
| 4C Centrifuge – Day 2 |  |
| 2 - 50 ml Conical Tubes | 16 - 50 ml Conical Tubes |
| 1 – Amicon Filter | 8 – Amicon Filter |
| 1 – Vacuum filter unit | 8 – Vacuum filter unit |
| 20-24 – 2 ml PLG Tubes | 160-192 – 2 ml PLG Tubes |
| 20-24 – 2 ml microcentrifuge tubes | 160-192 – 2 ml microcentrifuge tubes |
| 20-24 – 1.5 ml microcentrifuge tubes | 160-192 – 1.5 ml microcentrifuge tubes |
| 50 ml – AKC’ Buffer | 400 ml – AKC’ Buffer |
| 3 ml – 1xPBS w/Tween | 24 ml – 1xPBS w/Tween |
| 7.1 ul DNase | 56.8 ul DNase |
| 270 ul 10X DNase Buffer | 2160 ul 10X DNase Buffer |
| 140 ul DNase Stop Buffer | 1120 ul DNase Stop Buffer |
| 230 ul TE | 1840 ul TE |
| 250 ul Phenol:Chloroform | 2000 ul Phenol:Chloroform |
| 250 ul Chloroform | 2000 ul Chloroform |
| 25 ul 3 M sodium acetate (pH 5.5) | 200 ul 3 M sodium acetate (pH 5.5) |
| 1.5ul glycoblue | 12 ul glycoblue |
| 250 ul Isopropanol | 2000 ul Isopropanol |
